# Snf1 (AMPK) complexes containing the Sip1 β-subunit are required to maintain V-ATPase assembly and activity in young yeast cells

**DOI:** 10.64898/2026.12.12.773349

**Authors:** Fiza Hashmi, Aya Ibrahim, Priyatam Khadka, Patricia M. Kane

## Abstract

Acidification of mammalian lysosomes and yeast lysosome-like vacuoles is compromised as cells age, with consequences for proteostasis and nutrient signaling. V-ATPase proton pumps are the primary drivers of organelle acidification and are regulated by reversible disassembly of cytosolic and integral membrane subcomplexes. In yeast, vacuolar V-ATPases exhibit increased disassembly after ∼5 cell divisions and mutations that promote V-ATPase assembly extend lifespan. AMP-dependent kinase (AMPK) and the homologous yeast Snf1 complex are implicated in the lifespan extension associated with caloric restriction. Loss of Sip1, one of the three alternative β-subunits of the Snf1 complex, results in reduced V-ATPase assembly even in young cells (<5 cell divisions); loss of the other two β-subunits has little effect on V-ATPase assembly. Consistent with glucose-dependent V-ATPase reassembly, isolated populations of young wild-type cells achieve a lower vacuolar pH than old cells when glucose is added after a short glucose deprivation. This response is lost in *sip1Δ* mutants, where the vacuolar pH in young and old cells is comparable to old wild-type cells. *sip1Δ* cells have a shorter replicative lifespan than wild-type cells. The RAVE complex promotes V-ATPase assembly and a potential Snf1 phosphorylation site was recently identified in the unstructured C-terminal tail of RAVE subunit Rav1. Mutation to a non-phosphorylatable residue at this site compromises V-ATPase assembly and mutation to a phosphomimetic residue promotes assembly. These results suggest that Snf1 complexes containing the Sip1 β-subunit play a critical role in preserving V-ATPase assembly and vacuolar acidification in young cells and in determining replicative lifespan.

---

Mammalian lysosomes and yeast vacuoles are acidic organelles responsible for regulated degradation of cellular macromolecules and recycling of cellular building blocks (1, 2). Acidification of lysosomes and vacuoles is achieved by highly conserved V-ATPase proton pumps that couple cytosolic ATP hydrolysis to H^+^ transport into organelles (3). V-ATPases are multisubunit complexes comprised of a peripheral V_1_ subcomplex containing catalytic and regulatory ATP binding sites and an integral membrane V_o_ subcomplex containing the proton pore. Reversible disassembly of V_1_ from V_o_ subcomplexes is a major V-ATPase regulatory mechanism (4).

Reduced lysosomal acidification with age occurs across mammalian cell types (5) and is also seen in aged yeast cells (6–8). Increased lysosomal pH can reduce activity of lysosomal proteases, leading to accumulation of damaged proteins and disrupted nutrient signaling (5).

Multiple pathways can contribute to increased lysosomal or vacuolar pH, including unrepaired lysosomal damage and unbalanced cellular pH and amino acid homeostasis, as well as loss of function in the V-ATPase itself (3, 6, 9–11). We recently demonstrated that V-ATPases become more disassembled in aging yeast cells after about 5 cell divisions and this disassembly is accompanied by increased vacuolar pH (8). Highlighting the importance of V-ATPase assembly state in aging cells, mutation of the RAVE (regulator of the H^+^-ATPase of vacuoles and endosomes) complex that promotes V-ATPase assembly (12, 13) shortens both replicative and chronological lifespan, but deletion of a protein that drives V-ATPase disassembly (Oxr1)(14, 15) significantly lengthens lifespan (8). These results highlight the importance of V-ATPase assembly and function during aging, but the signals that cause V-ATPase disassembly at a defined point in the aging process are not yet clear.

Lysosomes and vacuoles are prominent sites of nutrient sensing and regulation through conserved central regulators of metabolism including mTORC1 and AMPK (2). mTORC1 is tuned to recognize conditions of nutrient abundance and thus is a key player in anabolic metabolism. AMPK is activated during conditions of glucose deprivation and other stresses and helps to both drive catabolic pathways and limit anabolic pathways (16). There is extensive crosstalk between mTORC1 and AMPK pathways and evidence that the balance of anabolic and catabolic pathways is altered during aging. Reduced anabolic metabolism and increased catabolic metabolism are associated with lifespan extension (17). Consistent with this, caloric restriction, defined as reduced dietary calories without nutrient deprivation, extends lifespan in organisms as diverse as yeast, *C. elegans*, *Drosophila*, and mice (17–19). In yeast, we found that caloric restriction, specifically growth on 0.5% rather than 2% glucose, restored both V-ATPase assembly and vacuolar acidification in older cells, suggesting that nutrient signaling is important in age-dependent V-ATPase disassembly (8).

In this work, we focus on the role of the yeast Snf1 kinase complex (20), the functional homolog of mammalian AMP-dependent kinase (AMPK), in determining V-ATPase assembly state and cellular lifespan. AMPK consists of a kinase subunit (α) in combination with regulatory (β and γ) subunits. In yeast the catalytic α subunit is encoded by the *SNF1* gene and the regulatory γ subunit by the *SNF4* gene; these two subunits assemble into heterotrimers with one of three alternative β-subunits. Like mammalian AMPK, Snf1 kinase is activated by phosphorylation. For Snf1, threonine 210 is phosphorylated by one of three upstream kinases (20). In this work, we find that V-ATPases are less assembled in both young and old cells lacking the Sip1 β-subunit, suggesting that mechanisms that support V-ATPase assembly in young cells are compromised. Consistent with this, vacuolar acidification is reduced and V-ATPase activity is lower in vacuolar vesicles isolated from *sip1Δ* cells. A mutation that disrupts function of Sip1-containing Snf1 complexes also exhibits decreased V-ATPase disassembly, suggesting that Sip1 is required to achieve the increased assembly normally seen in young cells. Recent data suggest that the RAVE complex subunit Rav1 may be a target of the Snf1 kinase. We find that point mutations in the unstructured C-terminal tail of Rav1 strongly impact V-ATPase assembly.

## RESULTS

### Different Snf1 heterotrimeric complexes have distinct effects on V-ATPase assembly

AMPK is implicated in longevity across many organisms, including yeast cells, and the beneficial effects of caloric restriction have been associated with AMPK activation (18). Snf1, the catalytic subunit of yeast AMPK, can operate in three distinct heterotrimeric complexes containing β-subunits Gal83, Sip2, and Sip1(21–24). The alternative β-subunits can recruit Snf1 to different locations and respond differently to stress signals, suggesting that they may direct AMPK activity to distinct, as well as common, substrates (22, 23, 25, 26).

The V_1_ C subunit (Vma5) localizes to the vacuole when the V-ATPase is assembled and active but is released to the cytosol when the enzyme disassembles (27). Yeast cells acquire a bud scar with each cell division and Calcofluor White (CW) binding to the bud scars allows determination of replicative age. To assess V-ATPase assembly during replicative aging, we correlated the subcellular localization of the Vma5-GFP subunit with replicative age in cells cultured in standard 2% glucose. In young cells (<5 bud scars), Vma5-GFP localized to the vacuolar membrane as a sharp, coherent ring, indicating tight association between the cytosolic V_1_ and membrane-embedded V_o_ sectors. (Figure 1a). Old cells had a higher level of cytosolic staining indicating partial V-ATPase disassembly.

**Figure 1:**
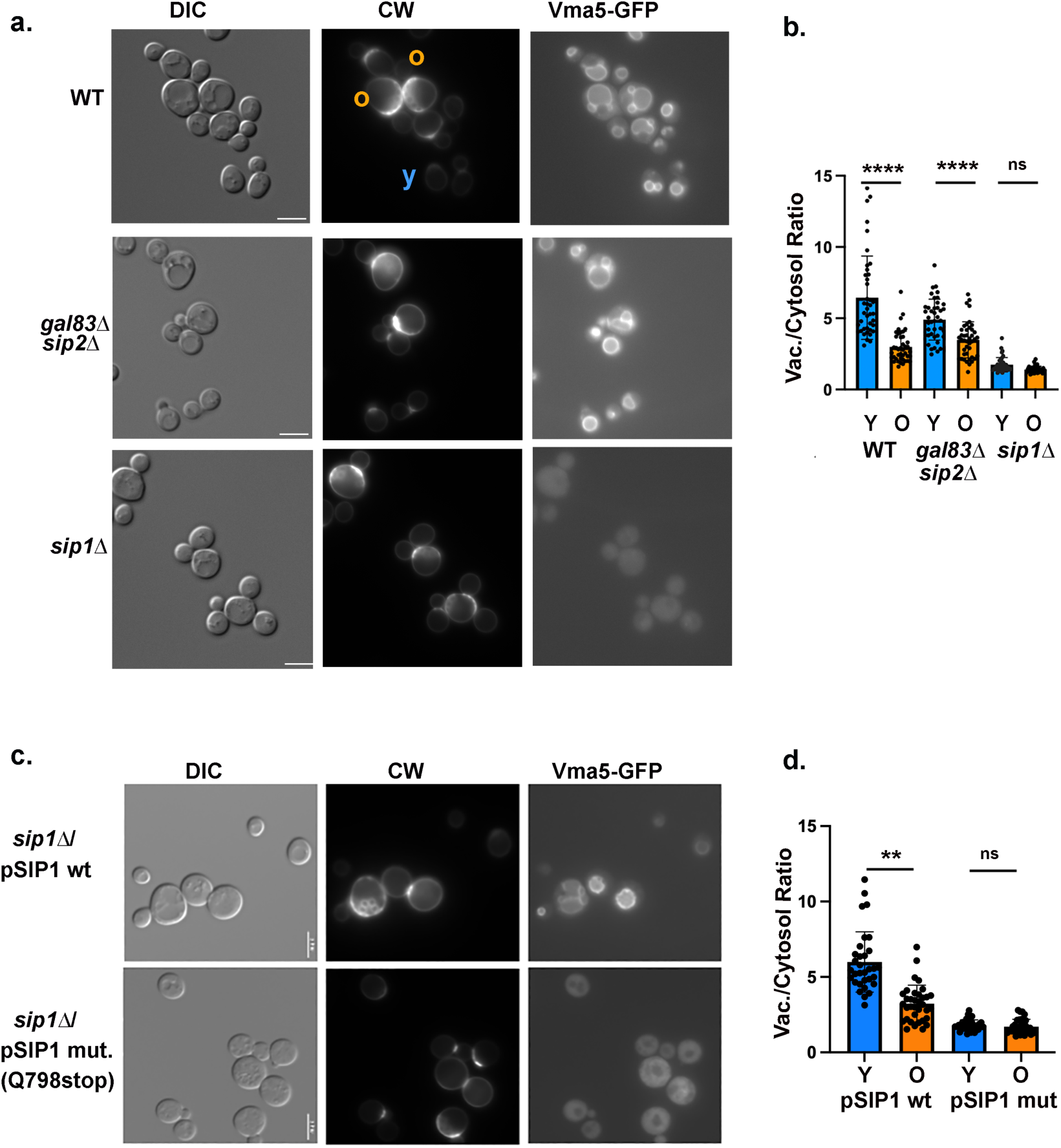
V-ATPase assembly in young and old cells from strains with different Snf1 β-subunit complexes. a. BY4741 Wild-type (WT) and congenic *gal83Δsip2Δ* or *sip1Δ* mutants containing Vma5-GFP were stained with calcofluor white (CW) to label bud scars and determine replicative age, then visualized under DIC or fluorescence optics as described in Materials and Methods. Identification of old (o) and young (y) cells is illustrated in the CW panel of the WT cells. b. Vma5-GFP staining in the cytosol and vacuole was measured from line scans as described in Materials and Methods to calculate vacuole/cytosol ratios for all three strains. Data from three biological replicates are combined, with each point representing the ratio from a single cell. The mean ratio ± S.D. is also indicated for each strain. c. A *sip1Δ* mutant containing Vma5-GFP in the MSY1212 background was transformed with plasmids containing the wild-type *SIP1* gene or the *sip1* containing the Q798stop mutation and then visualized as in a. Vacuole/cytosol ratios of the Vma5-GFP signal were determined from line scans as described in Materials and Methods. Cells were designated as young (≤5 bud scars) or old (>5 bud scars) based on CW staining. d. Data from three biological replicates are combined and mean ratio ± S.D. and significant differences are shown as in b. Scale bars in a. and c. correspond to 5 μm. Statistical significance was determined by ordinary one-way ANOVA with multiple comparisons. **** indicates P<0.001, ** indicate P<0.01, and ns=not significant, P>0.05.

We visualized Vma5-GFP in a *gal83Δ sip2Δ* mutant, in which Sip1 is the only β-subunit. As shown in Figure 1a, the Vma5 localizes to the vacuole in young cells, suggesting that Snf1 heterotrimers containing the Sip1 β-subunit are sufficient to support V-ATPase assembly. We also monitored Vma5-GFP localization in a *sip1Δ* strain (which contains intact *GAL83* and *SIP2*). In this strain, the V-ATPase is disassembled in young cells as well as old cells of the *sip1Δ* mutant.

The Vma5-GFP intensity at the vacuole and cytosol were determined from line scans across the cell and a vacuole/cytosol ratio was determined for each strain as described in Materials and Methods. As shown in Figure 1b, young cells have a significantly higher vacuole/cytosol ratio than old cells in both wild-type and the *gal83Δsip2Δ* mutant. However, there is no difference in vacuole/cytosol Vma5-GFP ratio between young and old cells of the *sip1Δ* mutant. These results implicate Sip1 in V-ATPase assembly in both young and old cells.

The three alternative β-subunits form complexes with the single copy Snf1 and Snf4 subunits, and loss of one β-subunit can perturb the balance of complexes containing the other two (26, 28). To dissect functions of the Sip1 β-subunit without perturbing the balance of complexes, Chandrashekarappa et al. (26) identified a truncation in Sip1 (*sip1*^Q789-stop^) that allows its assembly into the Snf1 heterotrimer but does not support kinase activity. In *sip1Δ* cells carrying plasmid-borne wild-type *SIP1*, Vma5-GFP localizes to the vacuolar membrane in young cells and shows more cytosolic staining in old cells, with cytosol/vacuole ratios very similar to wild-type cells (Figure 1c and d). However, in *sip1Δ* cells carrying a plasmid with the *sip1^Q789-stop^* mutation, Vma5-GFP is largely cytosolic in both young and old cells, supporting a specific role of Sip1-containing AMPK complexes in V-ATPase assembly rather than an effect of altered heterotrimer composition (Figure 1c and d).

### The AMPK β-subunit Sip1 is required for V-ATPase assembly in young cells

Growth of wild-type cells in 0.5% glucose (caloric restriction) increases the level of V-ATPase assembly in old cells (8). We compared Vma5-GFP localization in the *sip1Δ* mutant after growth in 2% glucose and 0.5% glucose and found that Vma5-GFP localization to the vacuole was not restored to young or old cells at 0.5% glucose (Figure 2a). To determine whether intact membrane-bound V_o_ subcomplexes were available for assembly of Vma5-GFP, we visualized integral membrane V-ATPase subunit Vph1 in *sip1Δ* cells. Vph1 does not reach the vacuolar membrane unless the V_o_ subcomplex assembles (29). As shown in Figure 2a, Vph1-mCherry is present at the vacuole in young and old *sip1Δ* mutant cells.

**Figure 2:**
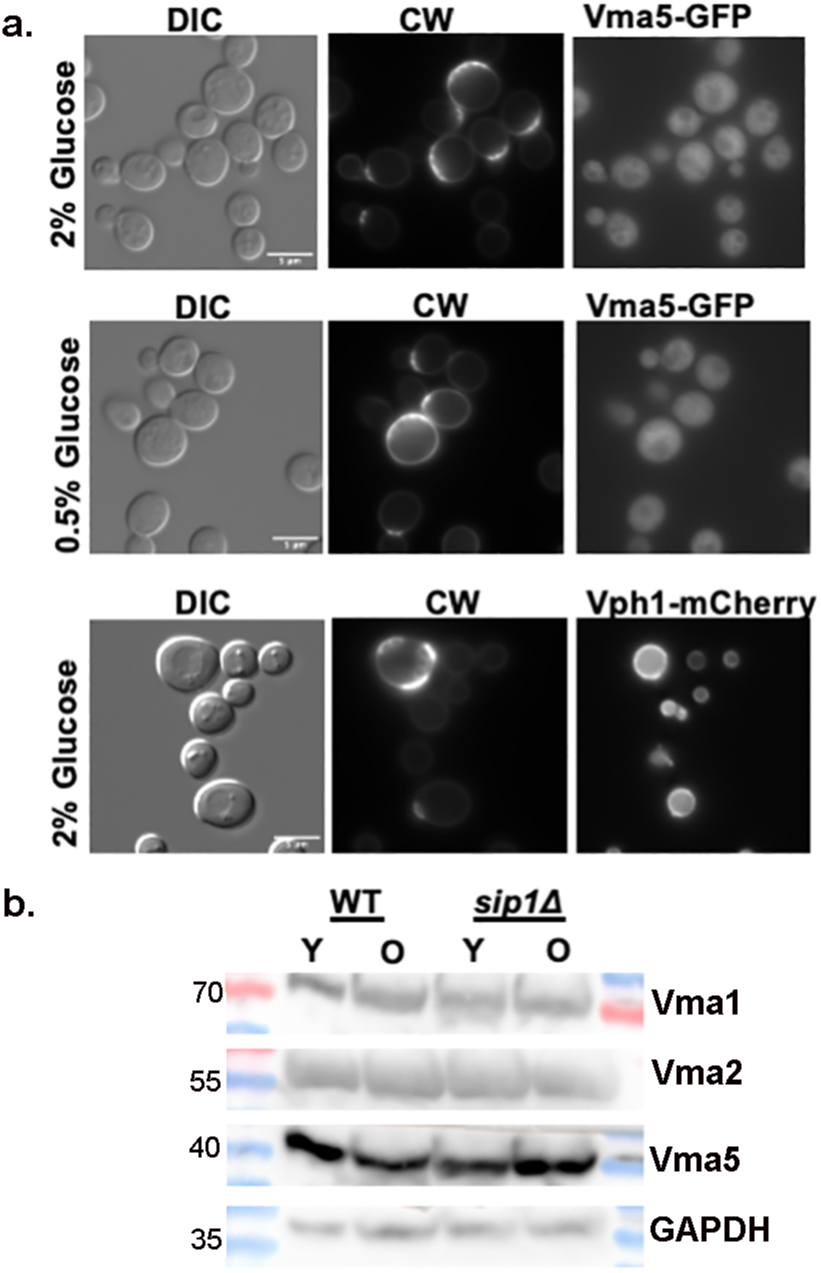
V-ATPase disassembly persists in the sip1Δ mutant at low glucose and despite the presence of wild-type levels of V_1_ and V_o_ subunits. a. BY4741 sip1Δ cells containing Vma5-GFP were grown in medium containing 2% (top row) or 0.5% (middle row) glucose, stained with CW, and then visualized as in Figure 1. BY4741 sip1Δ cells containing V-ATPase integral membrane subunit Vph1 fused to mCherry (bottom row) were grown in 2% glucose medium and the mCherry signal was visualized. Scale bar=5 μm b. Populations of young and old cells were separated by biotinylation of the cell wall and overnight growth of BY4741 wild-type or sip1Δ cells, followed by isolation of young and old cells by magnetic separation as described in Materials and Methods. Whole cell lysates were prepared from young and old cells and equal protein concentrations from each sample were separated by SDS-PAGE and immunoblotted. Blots of V_1_ subunits Vma1, Vma2, and Vma5, are shown along with GAPDH as a loading control. Molecular mass standards are indicated on the left.

In addition, we obtained enriched young and old populations of cells by surface biotinylation followed by magnetic streptavidin purification after overnight growth. Western blot analysis of whole cell lysates from age-enriched young and old cells indicated that V-ATPase protein levels remained stable across young and old populations in both wild-type and *sip1Δ* strains (Figure 2b). These data support a specific defect in V-ATPase assembly rather than expression or trafficking in the *sip1Δ* strain.

### Physiological effects of *sip1Δ* mutants on vacuolar function and longevity

Because Sip1 is required for V-ATPase assembly in both young and old cells, we hypothesized that it would be possible to detect reduced activity and assembly in vacuolar vesicles isolated from a mixed age population, which will be highly enriched in cells that have replicated ≤5 times. We isolated vacuolar vesicles from wild-type and *sip1Δ* cells and measured ATPase activity sensitive to concanamycin A inhibition (V-ATPase activity). We observed a significant reduction in activity in *sip1Δ* vacuoles compared to wild-type (Figure 3a). Consistent with the microscopy data, immunoblot analysis of the isolated vacuolar vesicles revealed a marked depletion of V_1_ subunits (Vma1 and Vma5) in the sip1Δ fraction while levels of V_o_ subunit Vph1 and vacuolar marker enzyme alkaline phosphatase (ALP) remain constant (Figure 3b). These results indicate that the reduced ATPase activity in the *sip1Δ* mutant stems from loss of the V_1_ subcomplex from the membrane.

**Figure 3:**
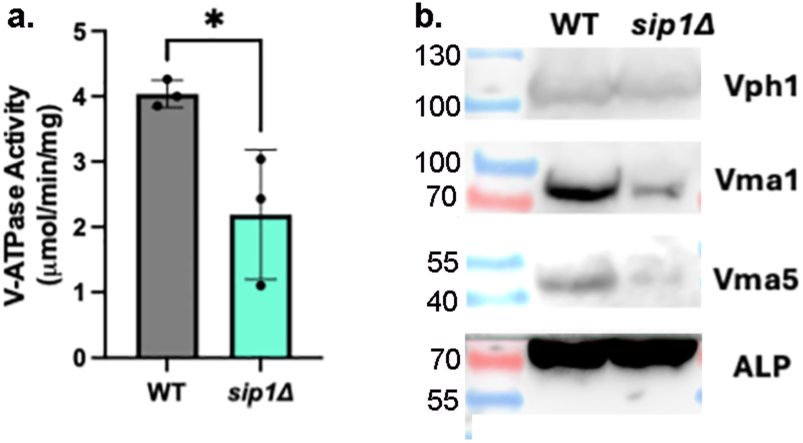
Vacuolar vesicles isolated from sip1Δ mutants show reduced V-ATPase activity and assembly. Vacuolar vesicles were isolated from three separate cultures of SF838-5Aα wild-type cells or a congenic *sip1Δ::kanMX* mutant strain. a. ATPase activity sensitive to 200 nM concanamycin A (V-ATPase activity) was determined and the average ± S.D. for the 3 biological replicates is shown. Statistical significance (P<0.05) was determined from a student’s t-test. b. Immunoblots of vacuolar vesicles from a single replicate probed with antibodies against V_o_ subunit Vph1, V_1_ subunits Vma1 and Vma5, and vacuolar membrane protein alkaline phosphatase (ALP). Equal amounts of vacuolar protein were loaded for each sample.

To assess vacuolar acidification in vivo, vacuoles from enriched young and old cell populations from wild-type and *sip1Δ* cells were loaded with the ratiometric pH sensor BCECF-AM (30). Following 30 min of glucose starvation, fluorescence was monitored to capture vacuolar pH dynamics upon glucose re-addition (Figure 4a). In young wild-type cells, glucose addition triggered rapid vacuolar acidification, a response previously established as V-ATPase-dependent (31). In contrast, old wild-type cells displayed less acidification, consistent with the V-ATPase assembly defects observed via microscopy. Notably, both young and old *sip1Δ* mutants phenocopied the aged wild-type cells. At the 8 min time point, there are significant differences between pH in young and old wild-type cells and between young wild-type and young *sip1Δ* cells. However, there is no significant difference between young and old *sip1*Δ cells (Figure 4b). Collectively, these results suggest that the glucose-responsive vacuolar acidification observed in young cells of the wild-type strain is lost in the *sip1Δ* mutant, consistent with the low levels of V-ATPase assembly and activity.

**Figure 4:**
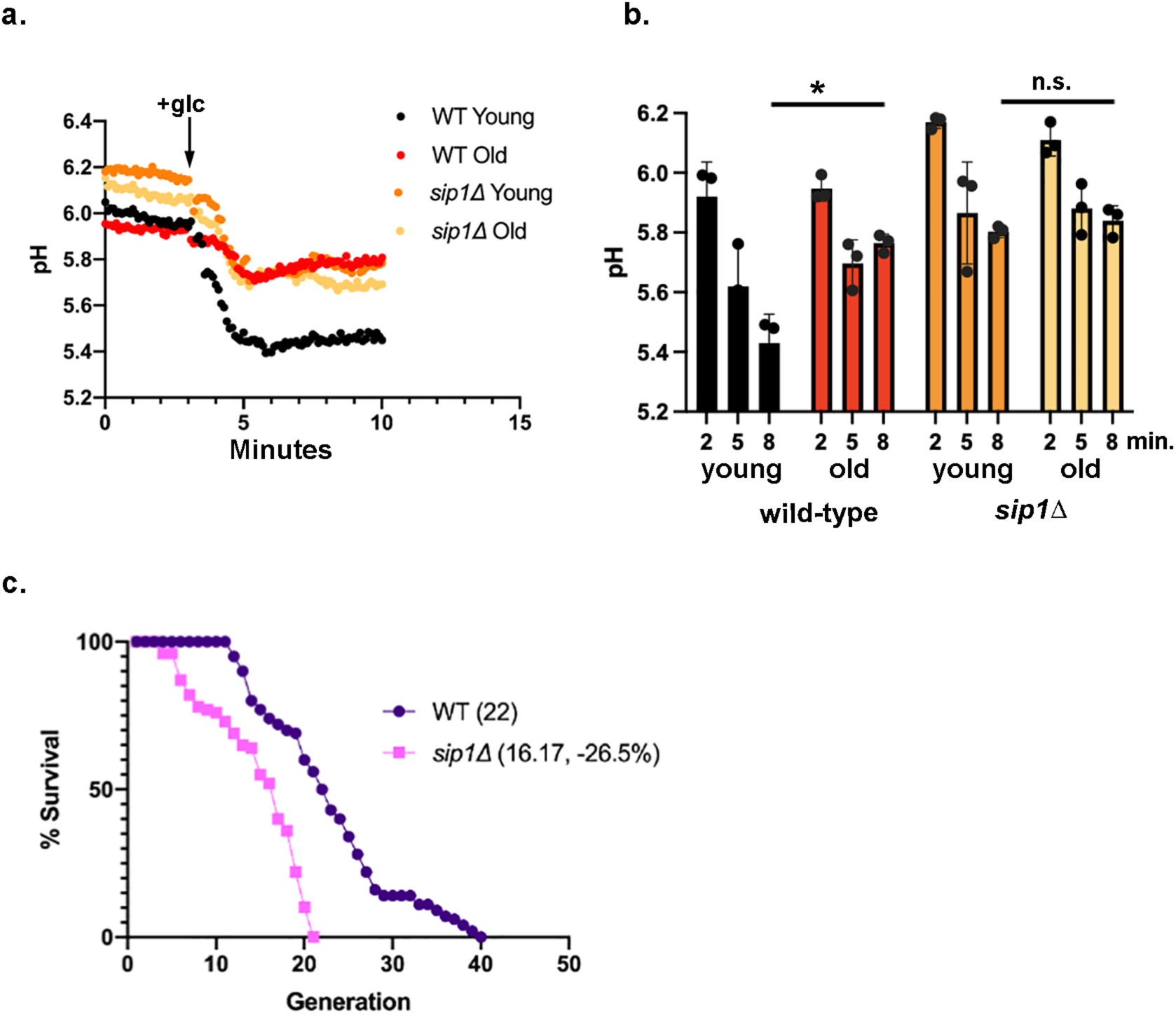
Vacuolar pH is increased and replicative lifespan shortened in the sip1Δ mutant. a. Young and old populations of cells from BY4741 wild-type cells and *sip1Δ* were obtained by biotinylation and streptavidin separation as in Figure 2. Cells were loaded with ratiometric pH indicator BCECF-AM, which enters the vacuole in yeast cells, the cells were deprived of glucose for 30 min, then fluorescence was monitored over time as described in Materials and Methods. Glucose (glc) was added to a 2% final concentration at 3 min. and fluorescence was monitored for a total of 10 min. Fluorescence ratios were converted to pH from calibration curves determined as described in Materials and Methods. b. pH measurements at 2 min (before glucose addition), 5 min (2 min after glucose addition) and 8 min (5 min after glucose addition) were determined for three biological replicates. The mean ± S.D. is shown for the indicated time points. Statistical significance was determined by two-way ANOVA followed by multiple unpaired t-tests with Welch correction to compare young and old cells; * represents p<0.05, n.s.= not significant (p>0.05). c. Survival curves obtained by daughter dissection of 30 cells each of wild-type BY4741 (WT) and BY4741*sip1Δ*.

To determine the impact of these defects on aging, we measured the replicative lifespan of *sip1Δ* strains via microdissection (Figure 4c). The *sip1Δ* mutant exhibited a shorter lifespan than wild-type cells, linking Sip1-mediated V-ATPase assembly in young cells to the regulation of replicative aging.

The V-ATPase assembly defects in *sip1Δ* mutants are observed during growth in 2% glucose, even though Snf1 activity is often, though not exclusively, associated with glucose deprivation. We assessed whether there was active Snf1 in young and old wild-type cells containing a triple FLAG (FLAG3)-tagged Sip1 by comparing the total and phospho-T210 (active) Snf1 in young and old cells isolated after growth in glucose-containing medium (Figure 5a). Total levels of Snf1 are similar between young and old cell populations. Both also contain phosphorylated Snf1, although old cells have up to 5 times more phosphorylated Snf1. The FLAG3-tagged Sip1 is present as a doublet in both young and old cells. These results suggest that active Snf1 complexes are available in young cells grown in glucose, though at low levels.

**Figure 5:**
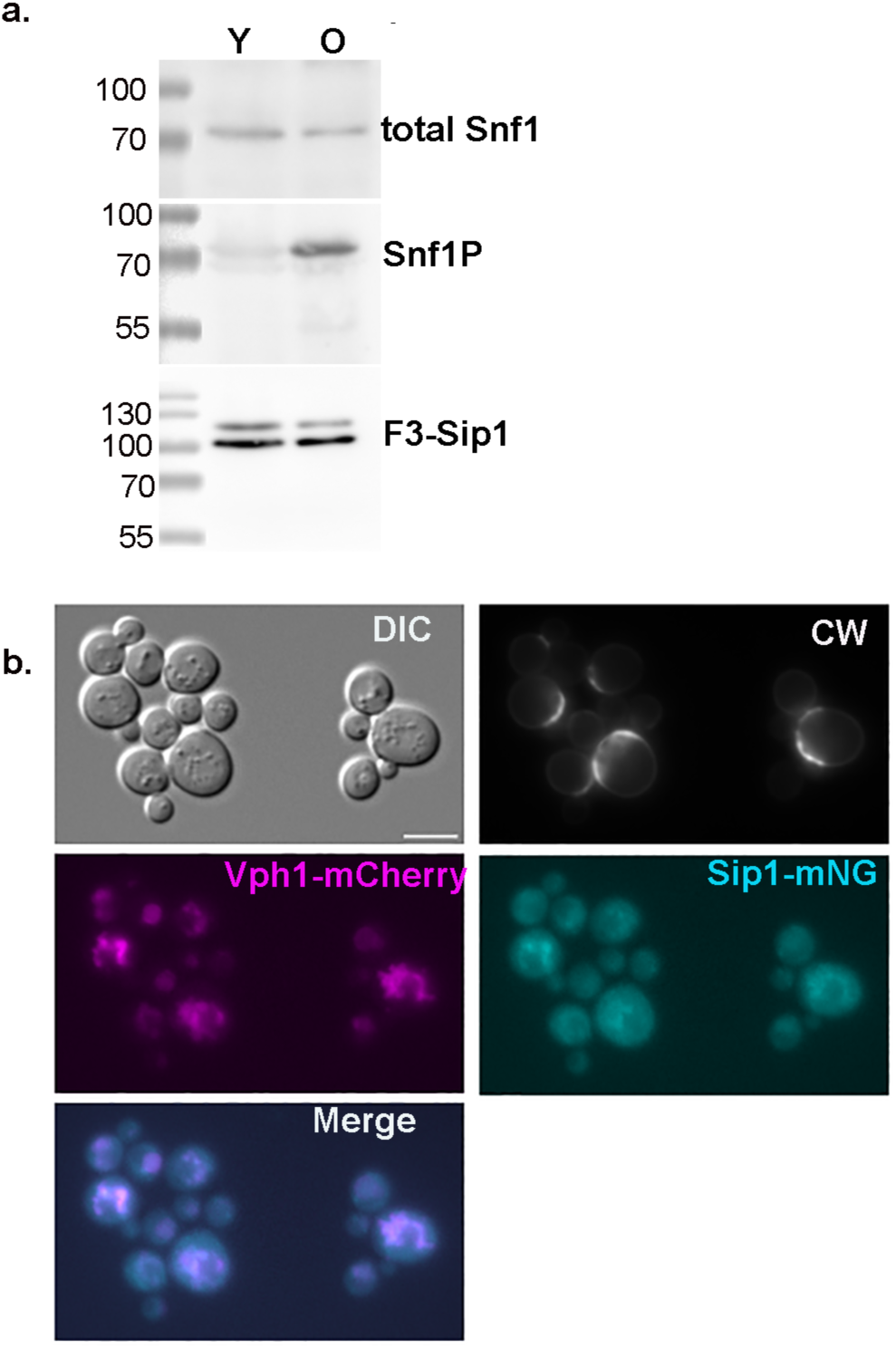
Snf1 and Sip1 levels and Sip1 localization in young and old cells. a. Young and old cell populations were isolated from BY4741*sip1Δ* cells containing an N-terminal triple FLAG-tagged Sip1 plasmid as described in Figure 2. Whole cells lysates were prepared as described in Materials and Methods and equal concentrations of lysate were separated by SDS-PAGE and visualized by immunoblotting with antibodies against total Snf1, phosphorylated (active) Snf1, and FLAG-tagged Sip1 (F3-Sip1). b. Images of wild-type cells containing both Sip1-mNeonGreen and Vph1-mCherry. Cells were stained with CW as in Figure 1. DIC, CW, Vph1-mCherry, and Sip1-mNeonGreen separate images and a merged mCherry/mNeonGreen image are shown. Scale bar = 5 μm.

Sip1 resides primarily in the cytosol but is the only AMPK β-subunit shown to target the Snf1 kinase to the yeast vacuole (23, 26, 32). We localized Sip1-mNeonGreen in cells containing vacuolar Vph1-mCherry. Consistent with previous results, Sip1-GFP appears to be largely cytosolic in both young and old cells, but small proportion of cells, both young and old, show vacuolar localization (Figure 5b).

### Could the RAVE complex be a potential target of Sip1-containing AMPK complexes?

The reduced assembly and activity of the V-ATPase in young cells containing the *sip1Δ* mutation suggest a defect in signaling V-ATPase assembly. The RAVE complex is required for V-ATPase assembly (33). Deletion of the largest RAVE subunit, Rav1, greatly reduces V-ATPase assembly (12, 13) and shortens replicative and chronological lifespan (8). Reduced levels of a second RAVE subunit, Rav2, in older cells contributes to reduced V-ATPase assembly during aging (8). In a global phosphoproteomic approach, Caligaris et al. (34) identified a high confidence Snf1-dependent phosphorylation site (S1219) predicted to be in the disordered C-terminal tail region of Rav1 that was not resolved in the cryo-EM structure of RAVE (Figure 6a) (35). We mutated this residue to aspartate (*rav1*^S1219D^) as a phosphomimetic mutation and to alanine (*rav1*^S1219A^) to prevent phosphorylation. As shown in Figure 6b, the *rav1*^S1219D^ mutation strongly supports assembly of Vma5-GFP at the vacuole. In contrast, there is much less assembly in the *rav1*^S1219A^ mutant. We created a strain containing both the *sip1Δ* and *rav1*^S1219D^ mutations and assessed Vma5-GFP localization (Figure 6c). In the presence of the *rav1^S1219D^* mutation, V-ATPase assembly is improved relative to the *sip1Δ* mutation alone (Figure 1). This suggests that a phosphomimetic mutation in the C-terminal disordered region of Rav1 can at least partially suppress the V-ATPase assembly defect of the *sip1Δ* mutant.

**Figure 6:**
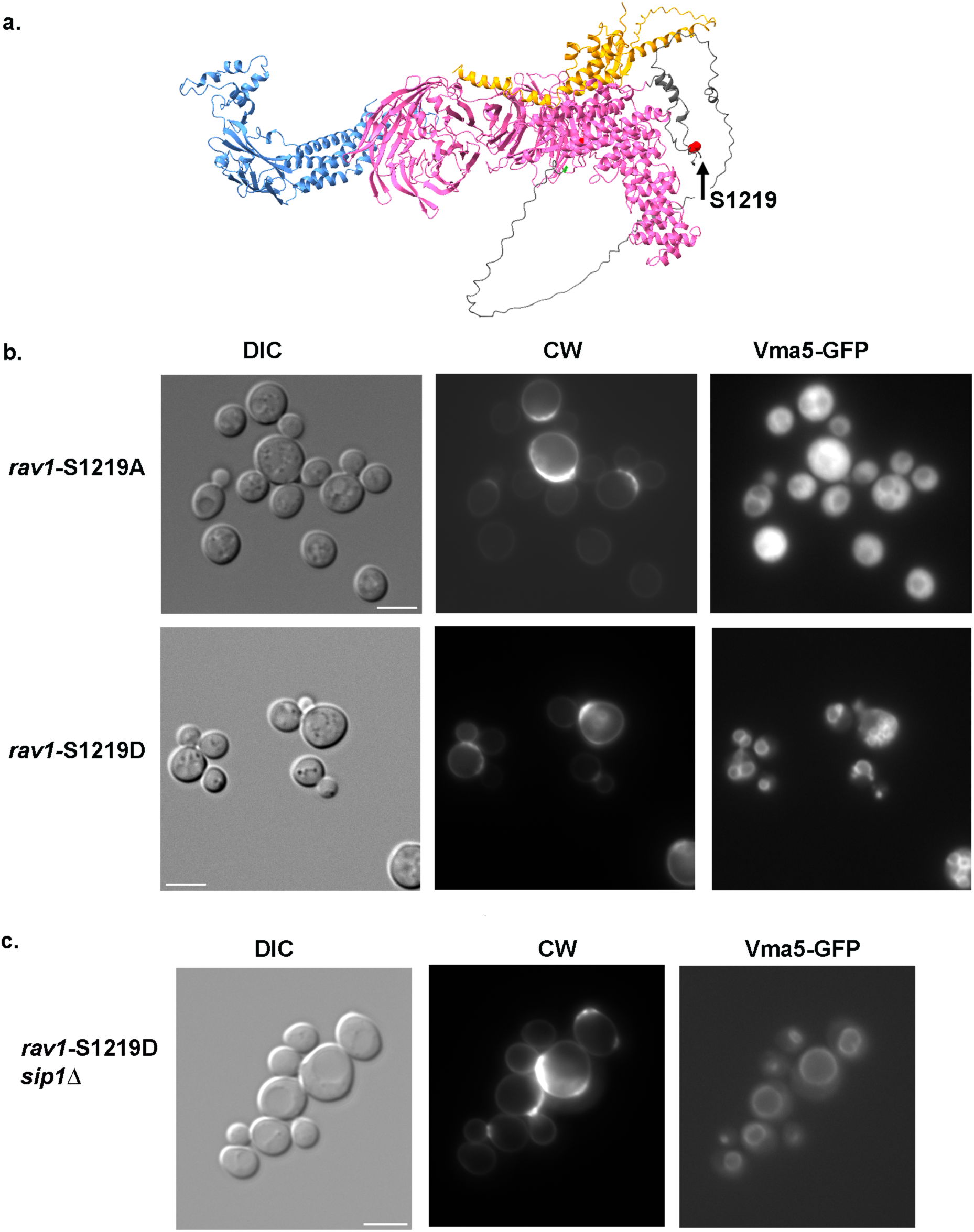
Mutations in the C-terminal domain of RAVE subunit Rav1 can mimic or suppress effects of the sip1Δ mutation. a. AlphaFold 3 model of yeast RAVE. Rav2 and Skp1 subunits are shown in blue and yellow, respectively. Rav1 is in pink, with the C-terminal disordered region in gray. The position of S1219 is indicated in red. b. Wild-type BY4741 cells and congenic *rav1*^S1219A^ and *rav1*^S1219D^ mutants containing Vma5-GFP were visualized as described in Figure 1. c. BY4741 *rav1*^S1219D^ cells containing Vma5-GFP were transformed with the *sip1*Δ::*kanMX* allele, stained with CW and bud scars and Vma5-GFP visualized as in Figure 1. Scale bar represents 5 μm.

## DISCUSSION

During replicative aging in yeast, daughter cells are “rejuvenated” relative to mother cells (36). However, vacuolar acidification and V-ATPase assembly are reduced after only 5-7 cell divisions (7, 8), and this decline may help initiate the long-term loss of function that accompanies aging (7, 19, 36, 37). This work provides evidence that the Sip1 β-subunit of the Snf1 complex is required for full V-ATPase assembly and vacuolar acidification, even in newborn daughter cells, and that replicative lifespan is shortened in its absence. In contrast to older wild-type cells (8), V-ATPase assembly was not restored by growth in reduced glucose (caloric restriction) in the *sip1Δ* mutant (Figure 2a). This is consistent with established links of caloric restriction to AMPK function (17, 19) and suggests that Sip1-containing Snf1 complexes promote V-ATPase assembly. Together, the data suggest these complexes may play a key role in young cells that impacts their aging trajectory (36).

Yeast Snf1 is generally viewed as a driver of catabolic pathways, active under conditions of nutrient deficiency (20), but we observe effects of the *sip1Δ* mutation in cells grown in both 0.5% and 2% glucose. However, Snf1 is also activated under numerous other stress conditions (16, 38). Glucose-grown cells maintain a basal level of phosphorylated Snf1 that is required for fully normal cell growth (16, 39), as demonstrated in Figure 5a. Ashrafi et al. demonstrated that *sip2Δ* cells exhibit a 40% shorter lifespan and accelerated aging, including nucleolar enlargement and fragmentation and increased levels of extrachromosomal rDNA circles, even when maintained in glucose. The aging phenotypes of *sip2Δ* were attributed to hyperactivation of Snf1, since they were suppressed by *snf4Δ* mutation (28). In their study they also found that *sip1Δ* had a 17% shorter replicative lifespan than wild-type cells but noted that it lacked the nuclear hallmarks of aging seen in *sip2Δ* cells. We observe a larger lifespan reduction in *sip1Δ* cells (26.5% lower than wild-type, Figure 4c), but this could be attributed to differences in strains or growth conditions. Importantly, compromised proteostasis is another hallmark of aging (40) not assessed by Ashrafi et al., which is likely to arise from the vacuolar acidification defect in *sip1Δ* cells. Because V-ATPase assembly is also compromised in the presence of the *sip1*^Q789stop^ mutation which preserves the distribution of β-subunits (26), the *sip1Δ* mutation appears to cause a loss of Snf1 function rather than gain of function from redistribution of the β-subunits (28). Taken together these data suggest that Snf1 complexes containing Sip1 and Sip2 are both required for full replicative lifespan but may impact different aging hallmarks.

The loss of function effects in *sip1Δ* suggest that Snf1 complexes containing the Sip1 β− subunit act on targets that are important for V-ATPase assembly and vacuolar acidification in young cells. It is intriguing that point mutations in the C-terminal intrinsically disordered region of Rav1 can have profound effects on V-ATPase assembly (Figure 6). Partial suppression of the V-ATPase assembly defect in the *rav1^S1219D^sip1Δ* strain could suggest that Rav1 is a substrate of Snf1/Sip1 complexes, but further experiments will be necessary to confirm this, as the mutation could also have indirect effects. Consistent with previous data (32), we see wild-type Sip1 predominantly localized to the cytosol in glucose, although there is a small population at the vacuole (Figure 5b). RAVE shuttles the V_1_ sector between the cytosol and the vacuolar membrane in response to changes in glucose levels (33). The RAVE complex is also largely cytosolic, with some vacuolar localization, during growth in glucose and rapidly recruits to the vacuolar membrane after glucose deprivation and readdition (41, 42). Notably, the initial evidence for Snf1 phosphorylation of Rav1 S1219 was obtained in cells deprived of glucose for 15 min. (34), but we see effects on V-ATPase assembly from mutation of this residue without glucose deprivation.

It is still unclear whether Sip1/Snf1 complexes are activated in daughter cells during the first few cell divisions or basal levels of Sip1-containing complexes support function in young cells. It is possible that newborn daughter cells are under significant nutritional stress that could potentially trigger stress-induced responses in Snf1. Most nutrient transporters at the yeast plasma membrane require the pH gradient established by the plasma membrane proton pump Pma1 (43). However, plasma membrane levels of Pma1 are quite low in newborn daughter cells which rely solely on newly synthesized Pma1 (6). The low levels of Pma1 in daughter cells are associated with a more acidic cytosolic pH (6), and cytosol acidification has been linked to Snf1 activation (38). Vacuolar pH oscillations have been observed in mother cells, and alkalinization of the vacuole, accompanied by release of vacuolar amino acid stores, occurs immediately before cell division (44). Daughter cells that cannot undergo these vacuolar pH oscillations fail to couple size control and cell cycle, possibly because of perturbed nutrient levels and signaling (44). Taken together, this combination of nutrient and pH challenges might contribute to Snf1 activation in young cells, even in the presence of ample extracellular glucose. The alternative β-subunits are believed to direct Snf1 to different substrates, but they may also skew requirements for activation of the Snf1 kinase. Sip1 is present in a relatively small proportion of Snf1 complexes (22, 26), so specific activation of Snf1 bound to Sip1 may not be obvious in whole cell measurements.

There is ample evidence for a role of AMPK in aging in higher eukaryotes (17, 45). Caloric restriction is one of the most universal drivers of lifespan extension and activation of AMPK may be an important component of its effects (17, 18). Lifespan extension by metformin has been attributed to AMPK activation (45). More recently, tethering of AMPK to the lysosome in *C. elegans* both extended lifespan in the animals receiving the construct and contributed to transgenerational longevity in their descendants (46, 47). Most studies have focused on the benefits of promoting catabolism through AMPK later in life, when increased catabolism and decreased anabolism appear to be beneficial. The work described here expands this picture by suggesting that the activity of AMPK early in life may be important for preserving lifespan.

## MATERIALS AND METHODS

Yeast strains: Strains analyzed were in the BY4741 (*MATa his3Δ1 leu2Δ0 met15Δ0 ura3Δ0*), BY4742 (*MATα his3Δ1 leu2Δ0 lys1Δ ura3Δ0*), MSY1212 (*MATa ura3-52 leu2 Δ 1 his3Δ200*), or SF838-5A (*MATα leu2-3,112 ura3-52, ade6 gal2*) backgrounds as indicated. (All strains are derived from the S288c lineage.) Vma5 was C-terminally tagged with GFP by PCR amplification from BY4742 containing Vma5-GFP::*HIS3* (ThermoFisher Scientific) or Vma5-GFP::*URA3* followed by transformation of the indicated strain, selection for the appropriate marker, and confirmation by PCR. *VPH1* was C-terminally tagged with mCherry amplified from pBS35 (48, 49), followed by genomic integration. *SIP1* was C-terminally tagged with mNeonGreen by amplifying the tag from a pFA6a-mNeonGreen-kanMX plasmid (Addgene #129099, deposited by Wei-Lih Lee) with adjacent *SIP1* sequences and integrating the product into BY4742 with selection on plates containing 200 μg/ml G418. The resulting BY4742 Sip1-mNeonGreen strain was crossed to BY4741 Vph1-mCherry and the diploid sporulated. Haploid strains containing both labeled subunits were obtained by tetrad dissection. The MSY1212, MSY528 (MSY1212 with *sip1Δ::HIS3* and pRS315 plasmids containing N-terminally FLAG3-tagged wild-type *SIP1* and *sip1*^Q798stop^ (26) were generous gifts from Allyson O’Donnell and Martin Schmidt (University of Pittsburgh).

In order to mutate *RAV1* at S1219, a Rav1CT sequence corresponding to amino acids 1126 through 1357 was cloned into plasmid pRS316, and nucleotides 3655-3657 (TCT), encoding serine 1219, were mutated to G^3655^A^3656^T (S1219D) or G^3655^CT (S1219A) by inverse PCR using Q5 polymerase (New England Biolabs) and confirmed by sequencing. The mutated Rav1CT sequences were released from the plasmid by digestion with Hind III and Sal I. A BY4741 *rav1Δ1150-1250::URA3* strain was prepared by integrating *URA3* into *RAV1* replacing the sequence for amino acids 1150-1250. This yeast strain was transformed with the Rav1CT sequences containing S1219A and S1219D and transformants were selected on 5-fluoroorotic acid-containing plates to select for replacement of the *URA3* gene. Genomic DNA was prepared from colonies able to grow in the presence of 5-fluoroorotic acid but unable to grow on minimal medium lacking uracil, and the mutations were confirmed by DNA sequencing.

Fluorescence microscopy: Strains containing fluorescent tags were grown to log phase in fully supplemented minimal medium (SC) containing either 2% or 0.5% glucose overnight, pelleted by centrifugation, then diluted into fresh medium containing 2% or 0.5% glucose and grown for an additional 2-4 hours. Cells were stained with CW by diluting a 1 mg/ml stock to a final concentration of 10 μg/ml in the cell suspension, 5 min prior to imaging. Cells were visualized with a 100x oil (NA 1.4) objective on a Zeiss Imager.Z1 fluorescence microscope with a Hamamatsu Fusion-BT camera and Zen 3.1 software. Cells were viewed through differential interference contrast (DIC) optics or fluorescence was visualized using a DAPI filter set for CW, a GFP filter set for GFP-tagged or mNeonGreen-tagged proteins, or a Texas Red filter set for mCherry-Vph1. In mixed age populations, cells with 5 or more bud scars were designated as old and those with less than 5 as young. Images were processed in FIJI. Vacuole/cytosol ratios were determined from line scans extending from cytosol through the vacuole (avoiding vacuole-vacuole junctions in cells with multiple vacuoles) and into the surrounding background. Plots of fluorescence intensity along the line were generated, and cytosolic staining (average of the first three points), vacuole (maximum intensity), and background (average of three points outside the cell) were determined. Background staining was then subtracted from the cytosolic and vacuolar intensities to obtain the cytosol/vacuole ratio. Images were obtained from at least three biological replicates, with each replicate corresponding to a distinct culture of yeast cells. Ratios for 10-15 old and the same number of young cells were quantitated for each replicate (generally with at least 3 different images quantified per replicate). The ratios from the three replicates were combined for analysis in Graphpad Prism, version 11. Statistical significance was determined by ordinary one-way ANOVA with multiple comparisons.

Age Enrichment: Age enrichment was performed as described by Jin et al. (50). Cells were collected from a 50 mL fresh overnight culture in YEP (yeast extract/ peptone medium) supplemented with 2% glucose to an OD_600_ of 1.0 and washed twice with cold phosphate-buffered saline (PBS), pH 7.4. Cells were pelleted by centrifugation and washed three times in cold sterile PBS, then labeled with 1.6 mg/ml EZ-Link Sulfo-NHS-LC-Biotin (Pierce) at room temperature for 30 min with gentle agitation. After labeling, the cells were washed three times with cold PBS, pH 8.0, to remove free biotin, and resuspended in YEP (yeast extract-peptone medium) supplemented with 2% glucose for growth overnight. After 16 hours, cells were pelleted by centrifugation and resuspended in 35 ml of cold PBS, pH 7.4 containing 2% glucose, mixed with 250 μl of a magnetic streptavidin bead suspension (Pierce), and incubated for 60 min at 4°C. The mixture, in a 50 mL conical tube, was loaded onto a magnetic separation column (Permagen) at 4°C to separate biotinylated cells and allow unbound cells to settle, and supernatant was removed by gently pipetting. Magnetically separated cells were subsequently washed three times by resuspending in 35 mL PBS, pH 7.4 supplemented with 2% or 0.5% glucose, repeating magnetic separation, and discarding the supernatant. After washing, cells were resuspended in 200 mL of YEP or SC supplemented with 2% glucose and allowed to grow for an additional 4 hours before obtaining the final “old” mother cells and “young” daughter cells. Cells were loaded on the magnetic separation column as described above and daughter cells obtained from the supernatant were pelleted by centrifugation to obtain a concentrated population of young cells. After the final wash, the magnetic beads were resuspended in 1 ml PBS 7.4 and centrifuged at 4000xg to concentrate the old population. The two populations were then used immediately for pH measurements or stored at -80°C for further biochemical analysis.

Whole Cell Lysates and Immunoblots: Cell pellets from age-enriched young and old cell populations were resuspended in hot cracking buffer (8 M urea, 5% SDS, 1 mM EDTA, 50 mM Tris-HCl, pH 6.8) and glass beads. The mixture was vortexed for 10 sec and incubated at 95 °C for 30 sec repeatedly for a total of 5 min. Cellular debris was pelleted by centrifugation at 16,000 × g for 2 min, and supernatants containing whole-cell extracts were used immediately or stored at −80° C until use. Protein concentration was measured by Lowry assay. Equal amounts of protein were separated by SDS-PAGE and transferred to PVDF membranes. Blots were blocked for 1 h in TBST (20 mM Tris-HCl pH 7.5, 150 mM NaCl, 0.05% Tween-20) containing 5% nonfat milk before incubating overnight with primary antibodies. Primary antibodies against V-ATPase subunits (all used at a 1:500 dilution) included mouse monoclonal antibodies: 7A2 against Vma5, 10D7 against Vph1, 8B1 against Vma1, and 13D11 against Vma2 (Kane, Kuehn et al. 1992). For visualization of FLAG_3-_Sip1 (F3-Sip1) and phosphorylated Snf1, anti-FLAG (Sigma), and anti-phospho AMPK (Cell Signaling) antibodies were used at 1:1000. An anti-His6 antibody (Sigma H1029), which recognizes an endogenous His8 repeat in yeast Snf1 (38), was used at a 1:1000 dilution to identify total Snf1. After washing three times with TBST buffer, HRP-conjugated goat anti-mouse secondary antibodies (Bio-Rad) were added at a final dilution of 1:2000 and incubated for 60 min at room temperature. The blot was washed again, incubated with Bio-Rad Clarity Western ECL substrate and imaged in an Azure Sapphire FL Biomolecular Imager. Molecular mass markers were included on every blot.

Vacuole Isolation and V-ATPase Activity Assay: Vacuoles were isolated from congenic SF838-5Aα wild-type and *sip1Δ::kanMX* yeast cells grown to logarithmic phase (OD_600_ 0.8–1.0) in YEP containing 2% glucose. Cells were then converted to spheroplasts using Zymolyase-100T, and isolated by flotation on two consecutive Ficoll gradients as described (51). V-ATPase specific activity was determined at 37°C utilizing an ATP-regenerating coupled enzyme assay (52). V-ATPase activity was calculated from the rate of NADH depletion the absence and presence of 200 nM concanamycin A.

Vacuolar pH Measurements: Vacuolar pH was measured using ratiometric fluorescent dye BCECF-AM (2’,7’-Bis-(2-carboxyethyl)-5-(and-6)-carboxyfluorescein-acetoxymethyl ester; Invitrogen) as described previously (30). Age-enriched populations of cells were loaded with BCECF-AM in YEP supplemented with 2% glucose. After washing with YEP to remove dye, cells were resuspended in YEP (without glucose), and incubated on a rotator for 30 min at 30°C. For fluorescence measurement, 20 μl of cell suspension was diluted into 3 ml 1 mM MES pH 5.0 buffer, and fluorescence intensities at excitation wavelengths 450 and 495 nm and emission wavelength 535 nm were monitored continuously in a Horiba Jovin Yvon Spectrafluor Max fluorometer with temperature maintained at 30°C. Glucose was added to a final concentration of 2% at the indicated time. The fluorescence ratio for each sample was calibrated for each strain in every experiment by clamping the pH to a range of values from 5.0 to 7.0 as described and the resulting calibration curve was used to convert the experimental fluorescence ratios to vacuolar pH. Statistical significance was assessed by two-way ANOVA followed by multiple unpaired t-tests with Welch correction.

Replicative Life Span: Replicative life span assays were performed on YEP, 2% glucose plates buffered to pH 5. Daughter cells were sequentially removed by micromanipulation (Steffen, Kennedy et al. 2009). Survival curves are pooled data from ∼30 cells of each strain. Kaplan-Meier survival curves were plotted with GraphPad Prism.

Modeling of the yeast RAVE complex: The yeast RAVE complex was modeled by providing sequences for the Rav2, Skp1, and Rav1 proteins to AlphaFold 3 (53). The resulting model is consistent with the cryoEM structure of yeast RAVE (54), but includes regions not resolved in the structure, including the disordered C-terminal domain of Rav1. The model was visualized using Chimera X (55).

## Acknowledgements

This work was supported by National Institutes of Health R35 GM145256 to PMK. The authors thank Drs. Allyson O’Donnell and Martin Schmidt for gifts of strains and plasmids, Dr. Marco Caligari for pointing out S1219 of Rav1 as a potential Snf1 phosphorylation site, Karan Bhatt for excellent technical assistance, and Will Anderson and Drew O’Reilly for assistance with strain construction.

## Significance statement

Yeast Snf1 (AMPK) complexes containing the Sip1 β-subunit promote V-ATPase assembly, vacuolar acidification, and replicative lifespan.

